# Glomerulus-Targeted Prednisolone Nanoparticles Attenuate Experimental Lupus Nephritis and Restore CDK2AP1-Associated Molecular Programs

**DOI:** 10.64898/2026.11.27.763648

**Authors:** Georgina Agyekum, Kristof Williams, Akshata Patne, Zhi Tian, Nohely Hernandez-Soto, David Raj Chellappan, Nathan Hall, Sebastian Cuadrao, Yuqian Tian, Lilliana Haight, Gitanjali Reddy, Liying Fu, Rahul Sharma, Subhra Mohapatra, Lei Wang, Shyam S. Mohapatra, Ruisheng Liu

## Abstract

Lupus nephritis (LN) is a severe manifestation of systemic lupus erythematosus driven by immune complex-mediated glomerular injury. Although systemic glucocorticoids remain a treatment cornerstone, cumulative toxicity limits their long-term use. We investigated the renal, molecular, and cellular responses to prednisolone-loaded liposomal nanoparticles targeting the collagen IV α3 chain of the glomerular basement membrane (Col4-α3-NPs). Female MRL/lpr mice received saline or Col4-α3-NPs for 8 weeks, with age-matched C57BL/6J mice serving as non-lupus references for whole-kidney data-independent acquisition proteomics. Renal function, histopathology, immune deposition, DNA fragmentation, and CDK2AP1 immunoreactivity were assessed. Cytokine-injured human podocytes and murine C166 endothelial cells were evaluated for apoptosis, metabolic viability, and soluble mediators. Col4-α3-NPs reduced overall proteinuria burden, lowered endothelial, glomerular, tubular, and composite histological injury scores, and decreased glomerular IgG deposition and renal TUNEL-positive staining, whereas C3d deposition and glomerular filtration rate did not differ significantly between groups. Exploratory proteomics identified 50 nominally treatment-responsive proteins linked to apoptosis, oxidative stress, Fc receptor signaling, and autophagy. CDK2AP1 abundance was reduced in untreated MRL/lpr kidneys and increased toward the wild-type range following treatment, a pattern confirmed by immunofluorescence. In vitro, targeted nanoparticles improved podocyte metabolic viability, shifted cell-survival profiles toward uninjured controls, and reduced selected inflammatory mediators, although responses varied by cell type and were not consistently specific to the targeted formulation. These findings associate glomerulus-targeted prednisolone treatment with reduced structural renal injury, remodeling of inflammatory and cellular-stress pathways, and restoration of CDK2AP1 abundance; however, the causal contribution of CDK2AP1 remains to be established.

## Introduction

Lupus nephritis (LN), one of the most severe organ manifestations of systemic lupus erythematosus (SLE), is a leading cause of kidney failure worldwide. SLE is a chronic autoimmune disease defined by loss of immunological self-tolerance, autoantibody production, and immune complex-mediated inflammation across multiple organs (1). An estimated 3.4 million people have SLE globally, with roughly 400,000 new cases per year (2,3). However, this burden is unevenly distributed: SLE predominantly affects women, particularly during their reproductive years, while individuals of African, Asian, and Hispanic ancestry experience a disproportionate burden of kidney involvement and severe disease (1,2). Kidney disease develops in up to 60% of adults with SLE, and 5-20% of those with LN progress to kidney failure within 10 years of diagnosis (1).

LN develops at the intersection of systemic autoimmunity and local renal inflammation. Circulating or locally formed immune complexes deposit within glomerular compartments, triggering complement activation, Fc receptor signaling, and leukocyte recruitment (1,4). The resulting cytokine and chemokine networks propagate injury across the glomerular filtration barrier - a structure comprising fenestrated endothelial cells, the glomerular basement membrane (GBM), and podocyte foot processes joined by slit diaphragms (5). Disruption of this barrier reduces glomerular perm selectivity and drives proteinuria. Podocytes and glomerular endothelial cells are not passive bystanders in this process; both actively respond to inflammatory stimuli and produce mediators that sustain intrarenal inflammation (6,7). This bidirectional crosstalk makes the glomerular compartment a rational target for site-directed therapy. Glucocorticoids remain the backbone of active LN treatment, but cumulative exposure carries substantial costs: infection risk, metabolic complications, and irreversible organ damage. Current guidelines therefore favor reduced doses and the lowest maintenance exposure compatible with disease control (8). To alleviate issues with systemic delivery, we developed a prednisolone-loaded liposomal nanoparticle conjugated to a collagen IV α3 (COL4A3)-binding peptide. The platform reaches COL4A3 within the GBM through the fenestrated glomerular endothelium. Earlier work confirmed preferential glomerular localization of these nanoparticles and improvements in renal functional and structural outcomes in lupus-prone mice at low prednisolone doses (9). Those findings established the platform’s therapeutic potential but left its mechanism unexplained - conventional measures such as proteinuria, histopathology, immune deposition, and glomerular filtration rate do not reveal the molecular programs altered by treatment. To identify molecular responses not captured by these outcomes, we applied quantitative whole-kidney proteomics. Renal omics studies have revealed substantial molecular heterogeneity across glomerular, tubular, interstitial, vascular, and immune compartments, and have implicated candidate pathways in LN pathogenesis and treatment response (10,11). Among the treatment-responsive proteins, cyclin-dependent kinase 2 - associated protein 1 (CDK2AP1), also known as p12(DOC-1), emerged as a candidate of interest. CDK2AP1 abundance was lower in untreated lupus-prone kidneys and restored in both healthy and nanoparticle-treated kidneys, consistent with an association with disease status and treatment response. CDK2AP1 has been implicated in the regulation of CDK2 activity, DNA replication, proliferation, and cell fate in nonrenal systems (12–14). However, its expression and biological relevance in LN remain poorly understood.

Building on our earlier efficacy work, this study examined the molecular and cellular responses associated with COL4A3-targeted prednisolone nano therapy. We combined whole-kidney proteomic discovery with tissue-level validation and assessed CDK2AP1 expression, cellular injury, apoptosis, and inflammatory mediator production in cytokine-injured human podocytes and mouse endothelial cells. We hypothesized that the protective effects of Col4-α3-targeted prednisolone nanoparticles in LN are associated with restoration of CDK2AP1 abundance, attenuation of caspase-dependent apoptosis, and remodeling of inflammatory mediator secretion in glomerular cells. Col4-α3-NP treatment reduced renal histopathological injury, glomerular IgG deposition, and renal apoptosis, and produced treatment-responsive changes in inflammatory and cellular-stress pathways. CDK2AP1 abundance rose toward wild-type levels with treatment. Complementary cellular studies showed the same pattern: improved viability and reduced production of selected inflammatory mediators. Together, these findings identify CDK2AP1 as a candidate protein associated with the response to Col4-α3-targeted prednisolone treatment.

## METHODS

### Animals and Ethical Approval

Kidney tissues were from the animal cohort described by Williams et al. (15). All procedures were approved by the University of South Florida Institutional Animal Care and Use Committee and conducted in accordance with the *Guide for the Care and Use of Laboratory Animals*. Mice were obtained from The Jackson Laboratory and acclimated for 3 weeks before treatment. Animals were housed under specific pathogen-free conditions at 22 ± 2°C with controlled humidity, five per cage, on a 12-h light/dark cycle with ad libitum access to standard chow and water. Body weight, food and water intake, and clinical signs of disease were monitored throughout the study, and predefined humane endpoints were applied per the approved protocol.

### Animal Models and Experimental Design

Female MRL/MpJ-Fas^^lpr^/J (MRL/lpr) mice were used as a spontaneous model of lupus nephritis (15–17), with age-matched female C57BL/6J mice serving as non-lupus controls. Females were selected because autoimmune and renal disease develop earlier and with greater severity than in males of this strain (15). Treatment began at 12 weeks of age, when renal disease is established (15,16). The original cohort, described by Williams et al. (15), comprised four groups of 10 animals: C57BL/6J plus saline, C57BL/6J plus Col4-α3-NPs, MRL/lpr plus saline, and MRL/lpr plus Col4-α3-NPs. Kidney tissue samples from four animals per group were randomly selected from the available samples of this cohort for the present proteomic analysis. Sample sizes for other outcomes are specified in the corresponding figure legends.

Col4-α3-NPs were prepared according to the formulation described by Wang et al. (9). Previously reported characterization showed approximately 100-nm liposomes by transmission electron microscopy, approximately 75% peptide-conjugation yield, an estimated 1,000 targeting peptides per liposome, and a prednisolone-to-lipid mass ratio of 1:5. Quality-control measurements for the present study showed a mean hydrodynamic diameter of 136.7 ± 6.9 nm and a polydispersity index of 0.303 ± 0.032 for Col4-α3-NPs, as determined by dynamic light scattering at 25°C across three independently prepared formulation replicates. Prednisolone encapsulation efficiency was 61.63%. Replicate-level measurements and characterization of the nontargeted and blank nanoparticle formulations are provided in Supplementary Table S1.

Model-cargo release was previously evaluated using calcein in PBS and 80% fetal bovine serum through 48 h, and plasma prednisolone profiles were assessed separately (9).

Col4-α3-NPs were administered by retro-orbital injection twice weekly for 8 weeks under 2% inhaled isoflurane anesthesia, delivering an average daily prednisolone-equivalent dose of 0.34 mg/kg/day (15). Saline controls received an equivalent volume of sterile saline by the same route on the same schedule.

### Proteinuria Assessment

Proteinuria was assessed weekly as previously described (15). Spot urine samples were collected from non-fasted mice at approximately 9:00 AM, yielding approximately 200 µL per collection. Samples were centrifuged at 400 × g for 5 min, and supernatants were stored at −80°C until analysis. Urinary protein concentration was measured with the Pierce BCA Protein Assay Kit (Thermo Fisher Scientific, Waltham, MA, USA), and creatinine was quantified by HPLC at the O’Brien Center Biomedical Resource Core, University of Alabama at Birmingham. Protein-to-creatinine ratios were calculated as the longitudinal measure of renal injury.

### Glomerular Filtration Rate Measurement

Glomerular filtration rate (GFR) was measured biweekly by transdermal FITC-sinistrin clearance. FITC-sinistrin was prepared at 28 mg/mL and administered by retro-orbital injection at 7 mg/100 g body weight. Clearance was recorded in conscious mice using the MediBeacon Preclinical MX Transdermal GFR Monitor (MediBeacon, St. Louis, MO, USA) and analyzed in MediBeacon Studio (v2.3), to derive absolute GFR. GFR was then normalized to body weight recorded on the measurement day. Changes from baseline were calculated by subtracting each animal’s pretreatment GFR from its GFR at each subsequent time point.

### Kidney Tissue Processing, Histology, and EGTI Scoring

At study termination or upon reaching a humane endpoint, mice were anesthetized with 2% isoflurane and perfused with physiological saline to remove circulating blood. Kidneys were collected, weighed, and divided for histologic, immunofluorescence, and proteomic analyses. Tissue was fixed for histology in 4% paraformaldehyde for 24 h, transferred to 70% ethanol for 24 h, and processed for paraffin embedding. Sections were cut at 4 µm and stained with hematoxylin and eosin.

Whole-section images were acquired at 4×-40× using an Olympus VS120 slide-scanning system (Olympus, Tokyo, Japan) at the Lisa Muma Weitz Advanced Microscopy and Cell Imaging Core, University of South Florida. Renal injury was graded with an adapted semiquantitative EGTI scoring system covering endothelial, glomerular, tubular, and interstitial compartments (18); scoring was performed by a board-certified pathologist blinded to experimental group. Seventy-five microscopic fields per animal were evaluated histologically, and the field-level scores were averaged to generate one animal-level score for each EGTI component.

The composite EGTI score was calculated as the mean of the four component scores. The animal was the experimental unit for statistical analysis, with four animals per MRL/lpr treatment group (n = 4/group).

### Immunofluorescence Staining

Paraffin-embedded kidney sections were deparaffinized, rehydrated, permeabilized, and blocked before antibody incubation. Sections were stained with antibodies against CDK2AP1 (Santa Cruz Biotechnology, Dallas, TX, USA; sc-390283; 1:50) or Nephrin (Abcam, Cambridge, UK; 1:500), each followed by an appropriate Alexa Fluor-conjugated secondary antibody. Glomerular immune deposition was assessed by staining endogenous IgG with Alexa Fluor 488-conjugated donkey anti-mouse IgG (Abcam, Cambridge, UK; 1:1,000) and C3d with a goat anti-mouse C3d antibody (R&D Systems, Minneapolis, MN, USA; 10 µg/mL) followed by Alexa Fluor 594-conjugated donkey anti-goat IgG (Abcam; 1:800). All sections were counterstained with DAPI-containing mounting medium and imaged under identical exposure, gain, objective, and illumination settings within each staining experiment.

For glomerular IgG and C3d quantification, glomeruli were outlined as regions of interest in Fiji ImageJ, and mean fluorescence intensities were measured after background subtraction. Individual glomerular measurements were averaged to yield one value per animal. All acquisition and quantification were performed blinded to treatment assignment. Four animals per MRL/lpr treatment group were included.

### TUNEL Staining

DNA fragmentation was detected in paraffin-embedded kidney sections using the Click-iT™ Plus TUNEL Assay for In Situ Apoptosis Detection with Alexa Fluor™ 594 dye (Invitrogen, Thermo Fisher Scientific; catalog no. C10618) per the manufacturer’s instructions. Nuclei were counterstained with DAPI, and all sections were imaged under identical acquisition settings.

### DIA-Based Kidney Tissue Proteomics

Kidney tissues were snap-frozen in liquid nitrogen, stored at −80°C, and shipped frozen to Biognosys (Newton, MA, USA) for proteomic analysis. Samples were homogenized in SDS lysis buffer and processed using a KingFisher Flex system. Proteins were reduced, alkylated, and digested overnight at 37°C with trypsin and Lys-C. Peptides were purified on Oasis HLB µElution plates, dried, reconstituted in 1% acetonitrile/0.1% formic acid, and spiked with Biognosys iRT calibration peptides. For DIA liquid chromatography-tandem mass spectrometry (DIA-LC-MS/MS), 800 ng of peptides per sample were separated on an Evosep One system and analyzed on a timsTOF HT mass spectrometer using diaPASEF acquisition. Data were processed in Spectronaut (v20.5) against the *Mus musculus* UniProt database. Peptide- and protein-identification false discovery rates were controlled at 1%. Processing included q-value filtering and cross-run normalization by local regression, without background-signal imputation.

Differential protein abundance was analyzed using limma linear models with empirical Bayes moderation. Proteins meeting an unadjusted p value < 0.05 and an absolute log fold change > 1 were classified as nominally differentially abundant and selected for exploratory analysis. No multiple-testing correction was applied to this selection. Volcano plots displayed log fold changes against -log (raw p values), highlighting proteins meeting both thresholds.

### Cell culture, cytokine-induced injury, nanoparticle treatment, and cell viability

Conditionally immortalized human podocytes were provided by Dr. Vladislav Levchenko (Staruschenko Laboratory, University of South Florida, Tampa, FL, USA) and were generated with a temperature-sensitive SV40 large T antigen (19). Podocytes were expanded at 33°C in RPMI-1640 supplemented with L-glutamine, 10% FBS, 1× insulin-transferrin-selenium, and 1% penicillin-streptomycin. For differentiation, cells were transferred to 37°C and maintained for 10-14 days with medium replaced every 2-3 days. C166 mouse yolk-sac endothelial cells (ATCC, CRL-2581) were cultured in DMEM supplemented with 10% FBS and 1% antibiotic-antimycotic solution (20) and subculture at 80-90% confluence. Both cell types were maintained in humidified incubators with 5% CO.

Differentiated podocytes and C166 cells were studied as separate monocultures. Inflammatory injury was induced by 24 h exposure to species-matched recombinant cytokines - IL-1β, IL-6, and IFN-γ at 10 ng/mL each (7) with human cytokines used for podocytes and mouse cytokines used for C166 cells. Cells were then treated for an additional 24 h in fresh cytokine-containing medium supplemented with the assigned formulation. In a preliminary dose-finding experiment, Col4-α3-NPs, free prednisolone, and blank nanoparticles were tested at prednisolone-equivalent concentrations of 0.113, 0.34, and 1.02 µg/mL; 0.113 µg/mL was selected for subsequent molecular and secretome analyses. Col4-α3-NPs were prepared and characterized as previously described (9); free prednisolone was dosed at the same prednisolone-equivalent concentration. Five groups were included per cell type: (1) unstimulated vehicle control, (2) cytokine injury plus vehicle, (3) cytokine injury plus Col4-α3-NPs, (4) cytokine injury plus free prednisolone, and (5) cytokine injury plus blank nanoparticles.

Cell viability was evaluated using the Cell Counting Kit-8 assay (CCK-8; Dojindo Molecular Technologies, Rockville, MD, USA) (21). Cells were seeded in 96-well plates at 3,000 per well in 100 µL of the appropriate medium, with three replicate wells per condition. After the injury and treatment period, 10 µL of CCK-8 reagent was added per well and plates were incubated at 37°C for 3 h. Absorbance was read at 450 nm, with medium-only wells used for background correction, and viability was expressed as a percentage of the unstimulated vehicle control. From parallel molecular-analysis plates, conditioned media were collected, aliquoted, and stored at −80°C for cytokine array profiling. Cells were harvested for RNA and protein extraction and analyzed by RT-qPCR and immunoblotting.

### Annexin V Apoptosis Assay

Apoptosis was assessed in differentiated human podocytes and C166 mouse endothelial cells using the BD Pharmingen™ FITC Annexin V Apoptosis Detection Kit I (BD Biosciences; catalog no. 556547) (22,23). The five treatment groups and species-matched cytokine injury protocol were as described above. Following treatment, floating and adherent cells were collected, washed twice with cold PBS, and resuspended in 1× binding buffer at 1×10 cells/ml. The cells were incubated with 5 µL FITC Annexin V and 5 µL propidium iodide for 15 min at room temperature in the dark, then analyzed by flow cytometry within 1 h. Unstained and single-stained controls were used for compensation and gating. Annexin V^+^/PI^−^ cells were classified as early apoptotic, and Annexin V^+^/PI^+^ cells were classified as late apoptotic/secondary necrotic.

### Cytokine Profiling of Cell Culture Supernatants

Cytokines in conditioned media were profiled with species-specific Proteome Profiler arrays (R&D Systems, Minneapolis, MN, USA). Human podocyte supernatants were analyzed with the Human XL Cytokine Array Kit (catalog no. ARY022B) and C166 supernatants with the Mouse XL Cytokine Array Kit (catalog no. ARY028), per the manufacturer’s instructions. Samples were combined with the detection antibody cocktail and incubated on blocked membranes overnight at 4°C. Membranes were washed, incubated with streptavidin-HRP for 30 min, and developed with Chemi Reagent Mix. Signals were captured with a ChemiDoc Imaging System and quantified by integrated-density analysis in Fiji ImageJ. Duplicate spots were averaged and normalized to the membrane positive controls.

### Statistical Analysis

Statistical analyses were performed using GraphPad Prism version 10 (GraphPad Software, San Diego, CA, USA) and limma. Data are presented as mean ± standard error of the mean (SEM), unless otherwise indicated. Longitudinal data were analyzed using repeated-measures analysis of variance (ANOVA), where appropriate. Two-group comparisons were performed using paired or unpaired Student’s t tests or Welch’s t tests, as appropriate. Other multiple-group comparisons used one-way repeated-measures ANOVA or two-way ANOVA. Specific tests and multiple-comparisons procedures are detailed in the corresponding figure legends. A two-sided *p* value < 0.05 was considered statistically significant, using multiplicity-adjusted *p* values where correction was applied. Unadjusted proteomics findings were classified as nominal and exploratory rather than confirmatory.

## RESULTS

### Col4-α3-targeted prednisolone nanoparticles attenuate renal disease progression in MRL/lpr mice (Figure 1)

Food intake, water intake, body weight, proteinuria, absolute glomerular filtration rate (GFR), and body weight-normalized GFR were monitored longitudinally in saline and Col4-α3-NP-treated MRL/lpr mice to assess general condition and renal disease progression (Figure 1A-G). Food intake differed between groups at weeks 15 and 17, although the direction of the difference varied between time points (Figure 1A). Water intake was higher in nanoparticle-treated mice at week 17 (Figure 1B), whereas body weight remained comparable between groups throughout the study (Figure 1C).

**Figure 1.**
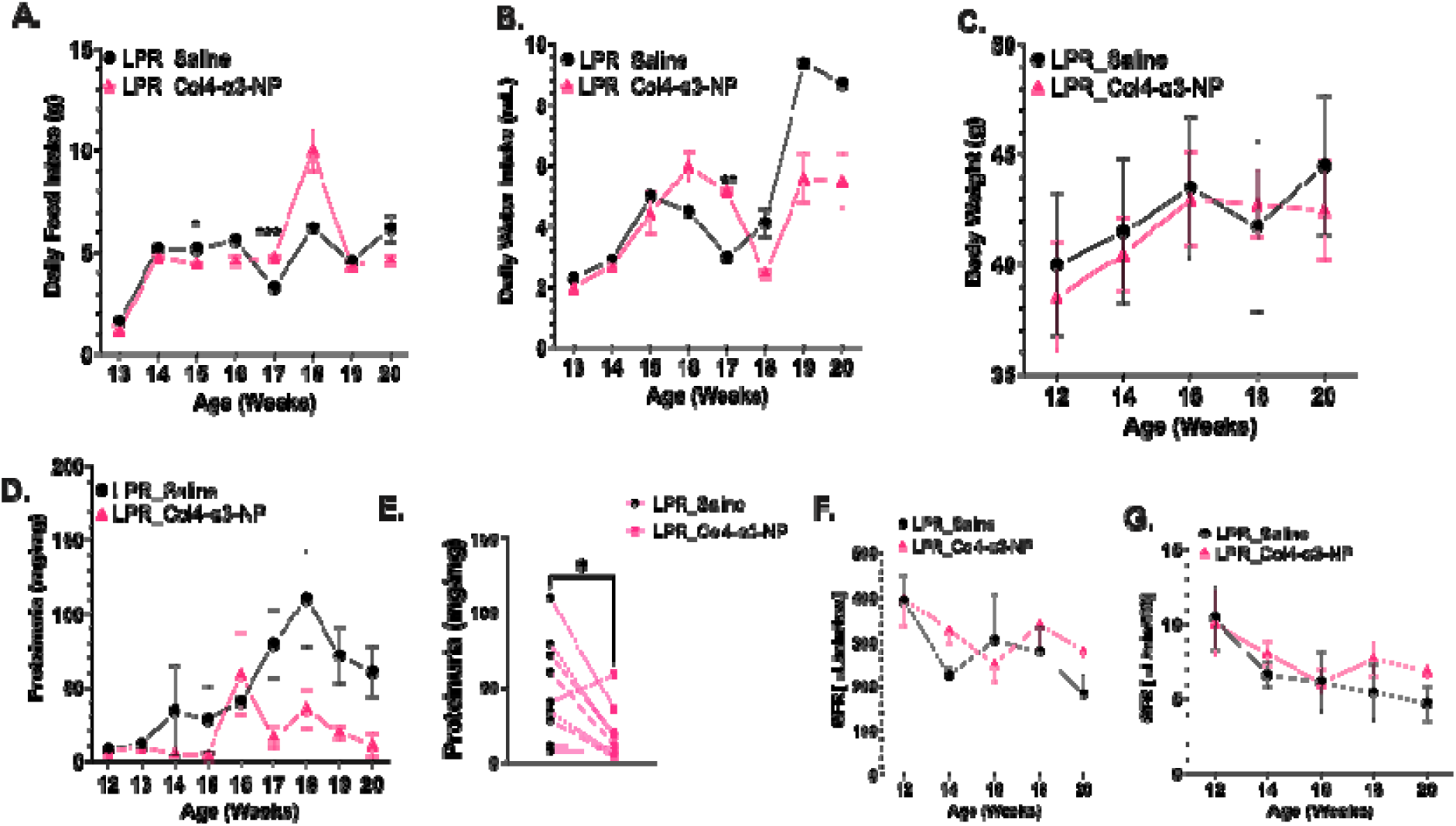
Longitudinal physiological and renal outcomes in MRL/lpr mice treated with Col4-α3-NPs. Female MRL/lpr mice (n = 4 per group) received saline or prednisolone-loaded liposomal nanoparticles targeted to the collagen IV α3 chain of the glomerular basement membrane (Col4-α3-NPs) and were monitored from 12 to 20 weeks of age. **(A)** Daily food intake. **(B)** Daily water intake. **(C)** Body weight. **(D)** Longitudinal urinary protein-to-creatinine ratio (proteinuria). **(E)** Paired comparison of mean proteinuria values between treatment groups at corresponding ages across the observation period. **(F)** Absolute glomerular filtration rate (GFR), measured by transdermal FITC-sinistrin clearance. **(G)** GFR normalized to body weight. Data in panels A-D, F, and G are presented as mean ± SEM. Longitudinal outcomes were analyzed using two-way repeated-measures ANOVA, with age as the within-subject factor and treatment as the between-subject factor, applying the Geisser–Greenhouse correction, followed by Šídák-adjusted multiple comparisons between treatment groups at each time point. Significant between-group differences were detected for food intake at weeks 15 and 17 and for water intake at week 17. No significant between-group differences were detected at individual time points for body weight, proteinuria, absolute GFR, or body weight-normalized GFR. However, the across-time proteinuria comparison shown in panel E demonstrated significantly lower proteinuria in Col4-α3-NP-treated mice (two-tailed paired t test, *P* = 0.0199) \**P* < 0.05, \*\**P* < 0.01, \*\*\**P* < 0.001, and \*\*\*\**P* < 0.0001.

Proteinuria increased markedly in saline-treated mice after 16 weeks of age, whereas nanoparticle-treated mice generally maintained lower values through the study endpoint (Figure 1D). Paired comparison across the observation period demonstrated significantly lower proteinuria following Col4-α3-NP treatment (P = 0.0199; Figure 1E).

Absolute GFR decreased numerically over time in saline-treated mice, whereas nanoparticle-treated mice exhibited higher mean values at later time points (Figure 1F). Body weight-normalized GFR showed a similar numerical pattern at the study endpoint, although values fluctuated during the observation period (Figure 1G). These GFR differences did not reach statistical significance. Overall, Col4-α3-NP treatment significantly reduced proteinuria across the observation period without affecting body weight, while the observed differences in GFR remained nonsignificant.

### Col4-α3-targeted prednisolone nanoparticles attenuate renal histopathologic injury in MRL/lpr mice (Figure 2)

H&E-stained kidney sections from saline-treated MRL/lpr mice showed prominent glomerular, tubular, endothelial, and interstitial abnormalities. Col4-α3-NP-treated mice had better-preserved architecture and fewer lesions (Figure 2A). EGTI scoring confirmed the difference: endothelial (p = 0.0473; Figure 2B), glomerular (p = 0.0248; Figure 2C), and tubular (p = 0.0366; Figure 2E) injury scores were all significantly lower in treated animals, as was the composite EGTI score (p = 0.0427; Figure 2D). Interstitial injury trended lower but did not reach significance (p = 0.0682; Figure 2F). Col4-α3-NP treatment thus reduced structural damage across the major renal compartments in lupus-prone mice.

**Figure 2.**
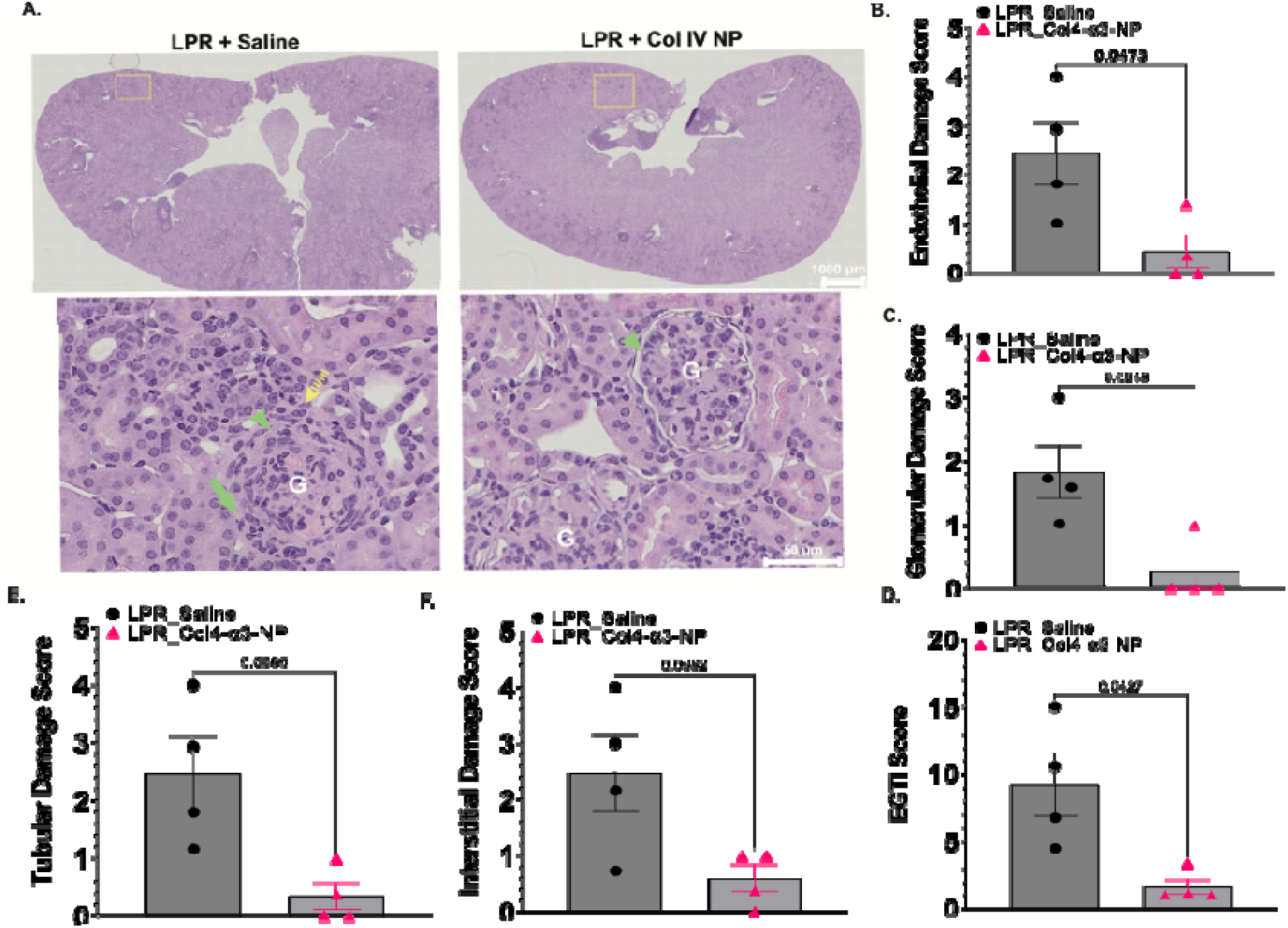
Col4-α3-targeted prednisolone nanoparticles attenuate renal histopathologic injury in MRL/lpr mice. **(A)** Representative low- and high-magnification images of H&E-stained kidney sections from saline- and Col4-α3-targeted prednisolone nanoparticle-treated MRL/lpr mice. Outlined regions in the low-magnification images are shown at higher magnification below. Arrows indicate representative renal lesions;(Green arrowhead = Bowman’s space, green arrow = Inflammatory infiltrate and yellow arrow = Glomerular hypercellularity). G denotes glomerulus. **(B–F)** Semiquantitative endothelial, glomerular, composite EGTI, tubular, and interstitial injury scores, respectively. Individual points represent separate animals (n = 4 per group), and bars show mean ± SEM. Exact p values are displayed; interstitial injury did not differ significantly between groups. Two-group comparisons were performed as described in the Methods. Scale bars, 1,000 µm and 50 µm.

### Col4-α3-targeted prednisolone nanoparticles reduce glomerular IgG deposition and DNA-fragmentation-associated renal injury without altering C3d accumulation (Figure 3)

To determine whether targeted prednisolone delivery affected glomerular immune deposition, kidney sections from saline- and Col4-α3-NP-treated MRL/lpr mice were stained for IgG and the complement fragment C3d. Saline-treated kidneys showed prominent glomerular IgG and C3d fluorescence with partial spatial overlap (Figure 3A). Col4-α3-NP treatment significantly reduced glomerular IgG fluorescence compared to saline (p = 0.0284; Figure 3B), while C3d fluorescence did not differ between groups (p = 0.2606; Figure 3C). TUNEL/dUTP staining was used to evaluate DNA-fragmentation-associated renal injury. Saline-treated kidneys had greater dUTP-positive staining and more prominent positive foci than nanoparticle-treated kidneys (Figure 3D). TUNEL fluorescence was significantly lower in Col4-α3-NP-treated animals (p = 0.0002; Figure 3E).

**Figure 3.**
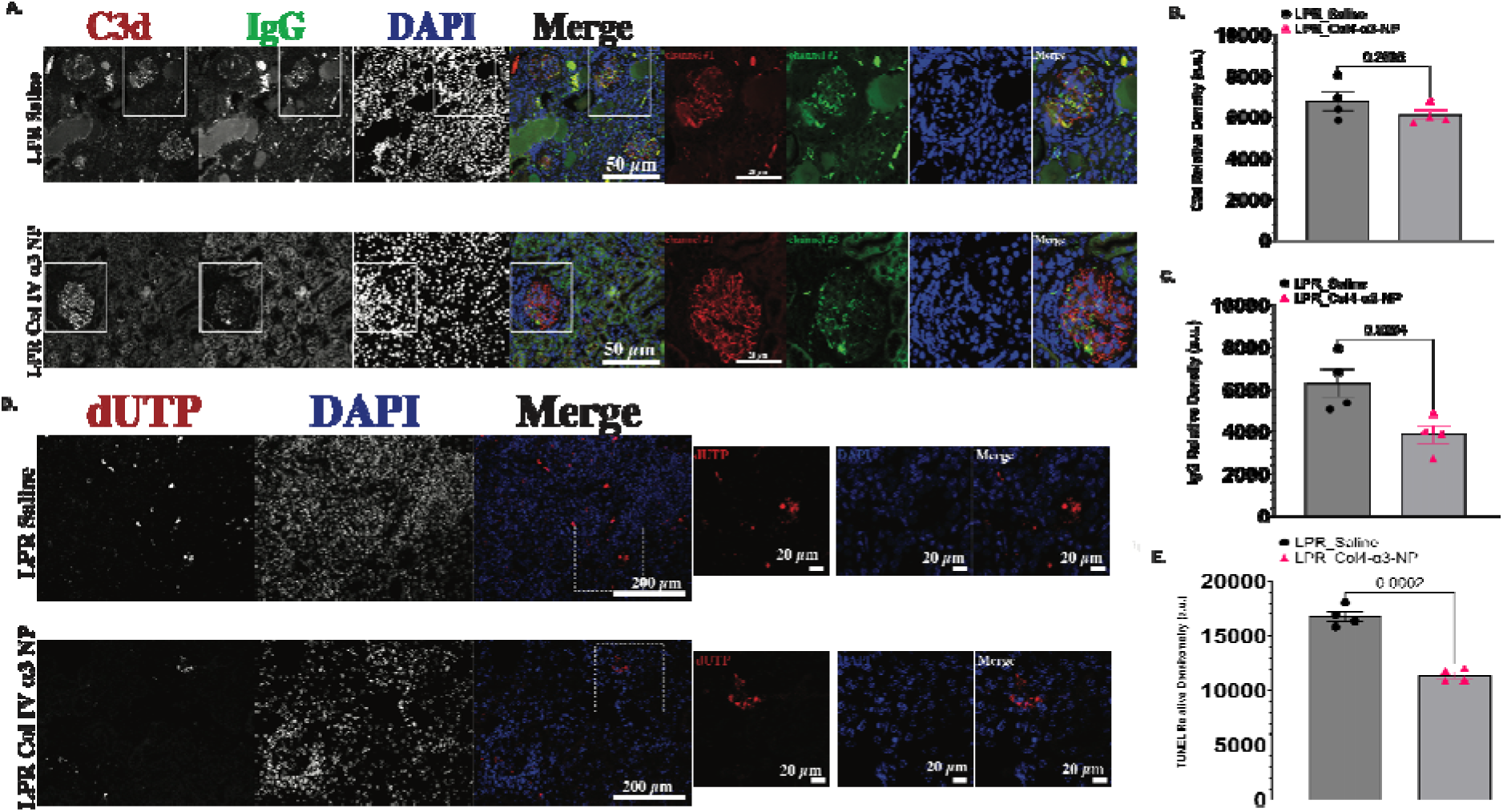
Col4-α3-targeted prednisolone nanoparticles reduce glomerular IgG deposition and DNA-fragmentation-associated renal injury without altering C3d deposition in MRL/lpr mice. (A) Representative immunofluorescence images of kidney sections from saline- and Col4-α3-NP-treated MRL/lpr mice stained for C3d (red), IgG (green), and nuclei (DAPI; blue). Merged images show the glomerular distribution and spatial overlap of IgG and C3d. Boxed regions are shown at higher magnification on the right. Scale bars, 50 µm for the lower-magnification images and 20 µm for the higher-magnification images. (B-C) Quantification of relative glomerular IgG and C3d fluorescence intensity, respectively. (D) Representative kidney sections showing TUNEL/dUTP-positive DNA-fragmentation signal (red) and nuclei (DAPI; blue). Boxed regions are shown at higher magnification on the right. Scale bars, 200 µm for the lower-magnification images and 20 µm for the higher-magnification images. (E) Quantification of relative TUNEL/dUTP fluorescence intensity. Individual points represent separate animals (n = 4/group), and bars show mean ± SEM. Groups were compared using unpaired two-tailed t tests; exact p values are displayed. All sections stained for the same target were imaged using identical acquisition settings.

Together, these findings indicate that Col4-α3-NP treatment reduced glomerular IgG accumulation and renal DNA fragmentation without affecting C3d deposition - a pattern consistent with attenuation of immune-complex-associated injury rather than broad suppression of complement.

### Kidney proteomics identifies treatment-associated remodeling of apoptosis-related pathways and restoration of CDK2AP1 abundance (Figure 4)

To characterize disease-associated and treatment-responsive changes in the kidney proteome, proteomic profiles from saline- and Col4-α3-NP-treated WT and MRL/lpr mice (n = 4/group) were compared by PCA. WT samples clustered tightly regardless of treatment. MRL/lpr samples showed greater dispersion, and while lupus control and lupus treatment samples partially separated, they remained overlapping - indicating treatment-associated proteomic remodeling without full normalization of the kidney proteome (Figure 4A). Comparing Col4-α3-NP-treated and saline-treated MRL/lpr kidneys at thresholds of p < 0.05 and |log FC| > 1 identified 50 nominally differentially abundant proteins: 24 increased and 26 decreased with treatment (Figure 4B). CDK2AP1 was among those with increased abundance. Exploratory Gene Ontology analysis of these treatment-responsive proteins showed enrichment of processes including intrinsic apoptotic signaling, mitochondrial cytochrome-c release, oxidative-stress responses, Fc receptor signaling, and autophagosome organization and assembly (Figure 4C). Pathway-gene mapping showed that several proteins contributed to multiple enriched processes, pointing to coordinated remodeling across cellular-stress, apoptosis, and autophagy pathways (Figure 4D). Heatmap analysis revealed two treatment-response patterns: suppression of proteins elevated in lupus controls, and restoration of proteins reduced in lupus controls toward WT levels (Figure 4E). CDK2AP1 showed the restoration pattern. Its abundance was significantly lower in saline-treated MRL/lpr kidneys than in WT controls (p = 0.0015) and significantly higher in Col4-α3-NP-treated than in saline-treated MRL/lpr kidneys (p = 0.00025), with levels shifting toward the WT range (Figure 4F). CDK2AP1 is therefore identified as a treatment-responsive candidate linked to apoptosis-related proteomic remodeling, though these associations do not establish that it directly mediates the therapeutic response.

**Figure 4.**
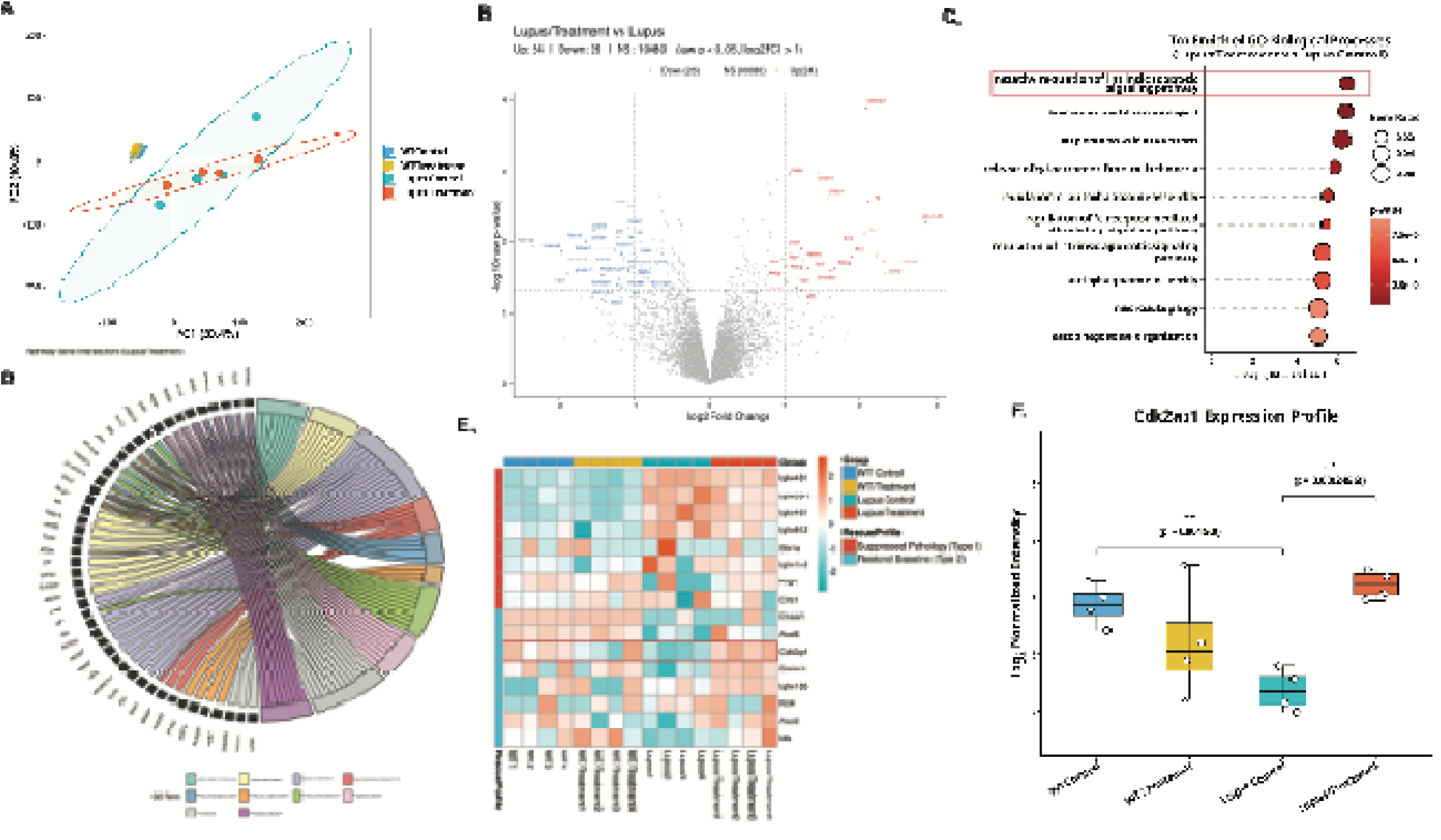
Col4-α3-targeted prednisolone nanoparticles remodel the lupus kidney proteome and increase CDK2AP1 abundance. **(A)** Principal component analysis of kidney proteomic profiles from WT control, WT treatment, lupus control, and lupus treatment groups. PC1 and PC2 accounted for 50.4% and 10.8% of the total variance, respectively. Ellipses summarize within-group sample dispersion. **(B)** Volcano plot comparing Col4-α3-NP-treated and saline-treated MRL/lpr kidneys. Proteins meeting the nominal thresholds of raw p < 0.05 and |log fold change| > 1 are classified as increased or decreased; CDK2AP1 is labeled among the proteins with increased abundance. **(C)** Gene Ontology biological-process enrichment analysis of treatment-responsive proteins. Dot size represents the gene ratio, and color represents the enrichment p value. The highlighted term denotes negative regulation of the intrinsic apoptotic signaling pathway. **(D)** Chord diagram mapping treatment-responsive proteins to enriched Gene Ontology biological processes. Protein sectors are connected to their associated biological processes by colored ribbons, illustrating shared pathway membership. **(E)** Heatmap of selected treatment-responsive proteins across the four experimental groups. Colors represent row-scaled protein-abundance values, ranging from lower abundance in blue to higher abundance in red. Row annotations distinguish proteins showing suppression of lupus-associated abundance patterns from those restored toward the WT baseline; CDK2AP1 is outlined. **(F)** CDK2AP1 protein abundance across WT control, WT treatment, lupus control, and lupus treatment groups. Individual points represent biological replicates (n = 4/group), and exact p values are displayed for the indicated comparisons. CDK2AP1 abundance was lower in lupus controls than in WT controls and increased following Col4-α3-NP treatment in MRL/lpr mice

### Col4-α3-targeted prednisolone nanoparticles increase renal CDK2AP1 immunoreactivity in MRL/lpr mice (Figure 5)

Kidney sections from saline- and Col4-α3-NP-treated MRL/lpr mice were co-stained for CDK2AP1 and nephrin, with nephrin marking glomerular regions as an anatomical reference. CDK2AP1 immunoreactivity was lower in saline-treated than in Col4-α3-NP-treated kidneys (Figure 5A). Quantification confirmed significantly higher CDK2AP1 fluorescence in treated animals (p = 0.0020; n = 4/group; Figure 5B), corroborating the proteomic findings. The staining pattern does not establish that CDK2AP1 expression is podocyte-restricted or that CDK2AP1 directly mediates the therapeutic response.

**Figure 5.**
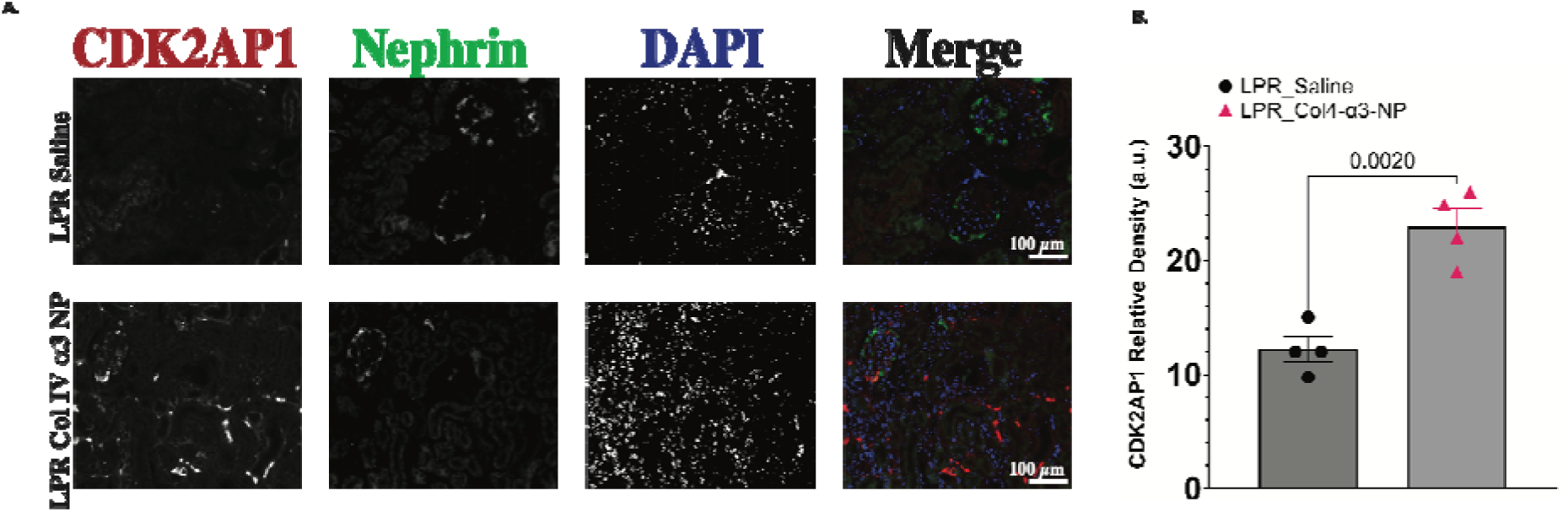
Col4-α3-targeted prednisolone nanoparticles increase renal CDK2AP1 immunoreactivity in MRL/lpr mice. **(A)** Representative immunofluorescence images of kidney sections from saline- and Col4-α3-NP-treated MRL/lpr mice stained for CDK2AP1 (red), the podocyte marker nephrin (green), and nuclei (DAPI; blue). Merged images show the renal distribution of CDK2AP1 relative to nephrin-positive glomerular regions. Scale bars, 100 µm. **(B)** Quantification of renal CDK2AP1 relative fluorescence density. Individual points represent separate animals (n = 4/group), and bars show mean ± SEM. Groups were compared using an unpaired two-tailed t test; the exact p value is displayed. Sections were imaged and analyzed using identical acquisition and quantification settings.

### Treatment-associated changes in cell-survival profiles following cytokine injury (Figure 6)

In both human podocytes and murine C166 endothelial cells, cytokine injury reduced the live-cell fraction and increased the early apoptotic and late apoptotic/secondary-necrotic fractions, as measured by Annexin V/PI analysis (Figure 6 A-D Col4-α3-NP treatment was associated with a shift in the cell-survival profile toward that of uninjured cells, although the magnitude of the response differed between cell types. Similar shifts were observed with blank nanoparticles and free prednisolone, suggesting that the response was not unique to the targeted formulation and may reflect contributions from the lipid carrier, prednisolone, or both. Because these monocultures lack an intact glomerular basement membrane, these experiments assess direct cellular responses to the formulations rather than Col4-α3-dependent glomerular localization or targeting.

**Figure 6.**
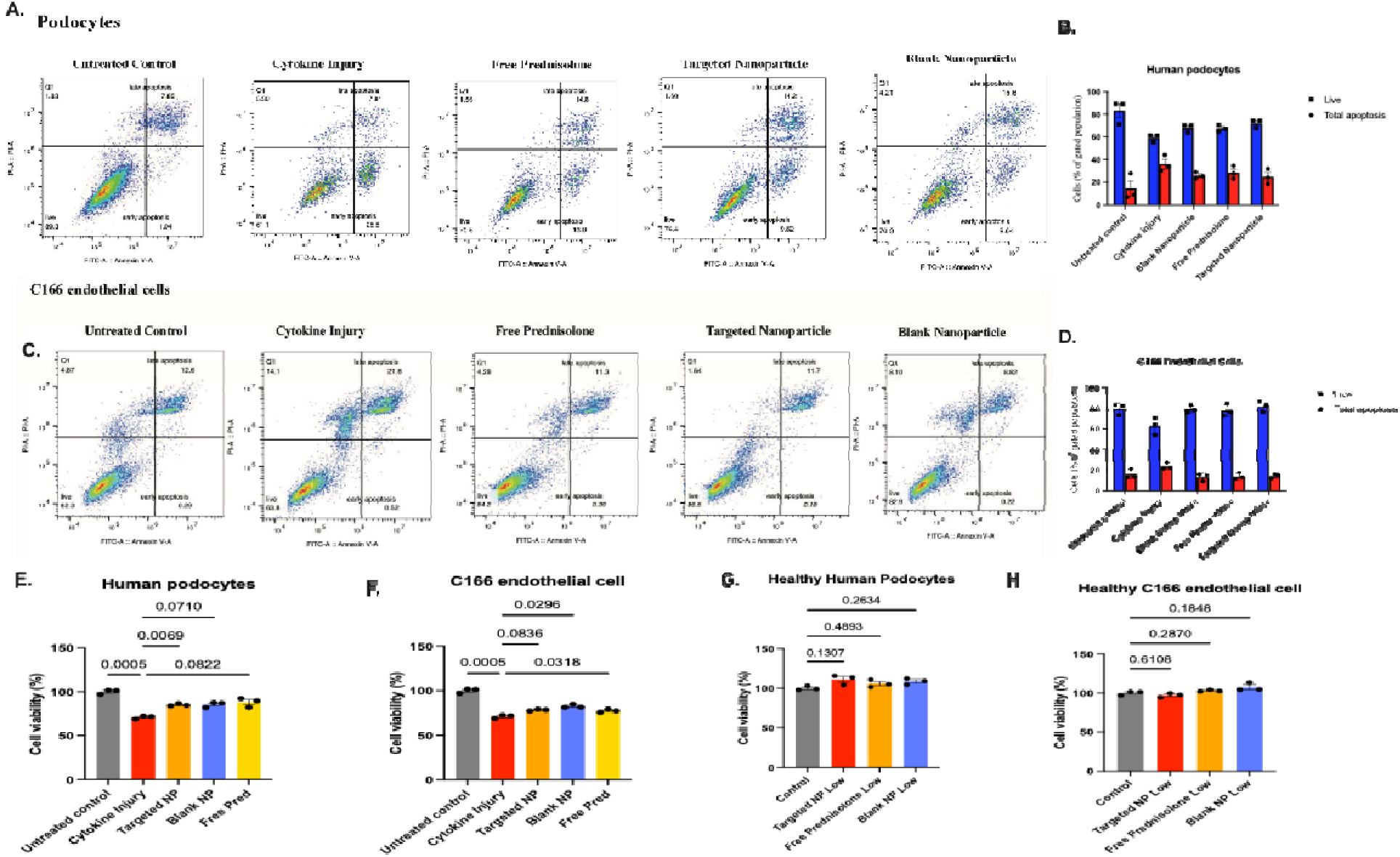
Col4-α3-targeted nanoparticles attenuate cytokine-induced apoptosis and loss of metabolic viability in human podocytes and murine C166 endothelial cells. **(A)** Representative Annexin V-FITC/propidium iodide flow-cytometry plots of human podocytes under untreated-control, cytokine-injury, free-prednisolone, targeted-nanoparticle, and blank-nanoparticle conditions. (B) Quantification of live cells and total apoptosis in human podocytes. **(C)** Representative Annexin V/PI plots of C166 endothelial cells under the corresponding experimental conditions. **(D)** Quantification of live cells and total apoptosis in C166 cells. Live cells were defined as Annexin V-negative/PI-negative, and total apoptosis was calculated as the sum of early apoptotic Annexin V-positive/PI-negative cells and late apoptotic Annexin V-positive/PI-positive cells. **(E-F)** CCK-8 metabolic-viability measurements in cytokine-injured human podocytes and C166 endothelial cells treated with targeted nanoparticles, blank nanoparticles, or free prednisolone. Values were normalized to the corresponding untreated control. **(G-H)** CCK-8 viability of uninjured human podocytes and C166 endothelial cells exposed to the same formulations at the tested low concentration. Data are presented as mean ± SEM with individual independent experiments shown (n = 3). CCK-8 data were analyzed using one-way repeated-measures ANOVA with Šídák correction for prespecified comparisons. Exact multiplicity-adjusted p values are displayed; p < 0.05 was considered statistically significant.

CCK-8 assay confirmed cytokine-induced viability loss in both cell types (adjusted p = 0.0005; Figure 6E-F). In podocytes, Col4-α3-NPs significantly improved viability relative to cytokine injury (adjusted p = 0.0069), while blank nanoparticles and free prednisolone did not (adjusted p = 0.0710 and 0.0822, respectively). In C166 cells, the pattern reversed: blank nanoparticles and free prednisolone significantly improved viability relative to cytokine injury (adjusted p = 0.0296 and 0.0318, respectively), while targeted nanoparticles did not reach significance (adjusted p = 0.0836).

None of the formulations significantly altered viability in uninjured podocytes or C166 cells (Figure 6G-H), indicating no detectable basal cytotoxicity. Col4-α3-NPs thus attenuated cytokine-associated apoptosis and viability loss, with the extent of protection depending on cell type and assay.

### Targeted nanoparticles reduce cytokine-responsive soluble mediators in human podocytes and murine endothelial cells (Figure 7)

To determine whether targeted nanoparticle treatment altered soluble mediator profiles during inflammatory injury, conditioned media from cytokine-injured human podocytes and C166 endothelial cells were analyzed with species-specific cytokine arrays (n = 3 per condition).

**Figure 7.**
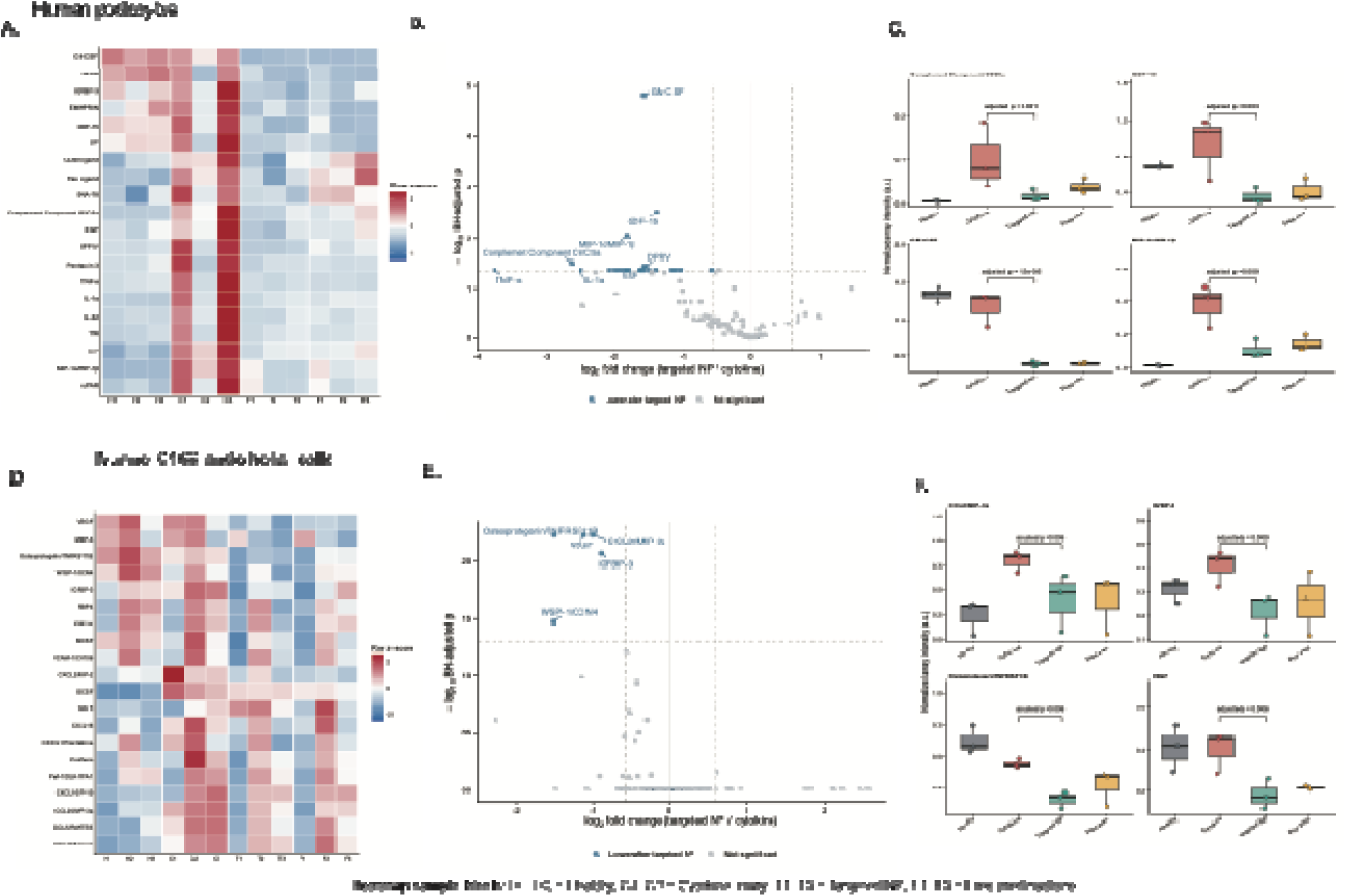
Targeted prednisolone nanoparticles reduce cytokine-responsive soluble mediators in human podocytes and murine C166 endothelial cells. (A, D) Heatmaps of the 20 highest-ranked treatment-responsive analytes in human podocytes and C166 endothelial cells, respectively. Columns represent individual samples: H1–H3, healthy; C1–C3, cytokine injury; T1–T3, targeted nanoparticles; and F1–F3, free prednisolone. Colors represent row-scaled z-scores, with red indicating higher and blue indicating lower relative abundance. (B, E) Volcano plots of the targeted-nanoparticle-versus-cytokine contrast. The x-axis represents log fold change, and the y-axis represents −log Benjamini–Hochberg-adjusted p value. Colored analytes met both the adjusted p < 0.05 and 1.5-fold-change thresholds. (C) Normalized relative array intensities for complement component C5/C5a, GDF-15, GM-CSF, and MIP-1α/MIP-1β in human podocytes. (F) Corresponding measurements for CCL20/MIP-3α, IGFBP-3, osteoprotegerin/TNFRSF11B, and VEGF in C166 endothelial cells. Individual points represent independent experiments (n = 3); boxes show the median and interquartile range. Brackets indicate targeted-nanoparticle-versus-cytokine comparisons, with Benjamini–Hochberg-adjusted p values displayed. Human and mouse datasets were analyzed separately using blocked limma models with correction for multiple testing; cross-platform intensities were not compared. IL-6, IL-1β, and IFN-γ were excluded from secretion-based interpretation because they were added exogenously as the inflammatory stimulus.

Heatmap and volcano-plot analyses showed a predominantly downward mediator response to targeted nanoparticles relative to cytokine injury, although the specific mediators affected differed between cell types (Figure 7A, B, D, and E).

In human podocytes, Col4-α3-NPs reduced complement component C5/C5a (adjusted p = 0.031), GDF-15 (adjusted p = 0.003), GM-CSF (adjusted p = 1.5 × 10), and MIP-1α/MIP-1β (adjusted p = 0.009; Figure 7C). In C166 cells, targeted treatment reduced CCL20/MIP-3α (adjusted p = 0.006), IGFBP-3 (adjusted p = 0.009), osteoprotegerin/TNFRSF11B (adjusted p = 0.006), and VEGF (adjusted p = 0.006; Figure 7F). Free prednisolone produced directionally similar changes for several mediators, though its efficacy relative to targeted nanoparticles cannot be determined from these data, as no direct comparison was made. Interestingly, some of the soluble mediators that were reduced by the targeted NP treatment were independent of the cytokine-injury, especially in podocytes.

Targeted nanoparticles reduced multiple cytokine-responsive mediators across both cell models, with cell-type-specific profiles. Because the human and mouse arrays contain different analytes and intensity scales, these results indicate a convergent treatment direction rather than quantitative equivalence across species.

## Discussion

This study characterizes renal, molecular, and cellular responses associated with Col4-α3-targeted prednisolone nanoparticle treatment in experimental lupus nephritis. In MRL/lpr mice, treatment reduced proteinuria, relatively preserved late GFR, lowered histopathologic injury scores, decreased glomerular IgG deposition, and reduced TUNEL/dUTP-positive DNA fragmentation. In cytokine-injured podocytes and endothelial cells, the targeted nanoformulation improved cell-survival profiles and reduced multiple soluble inflammatory mediators. These findings link organ-level renal protection with CDK2AP1 restoration, reduced injury-associated cell death, and cell-specific inflammatory remodeling. Reduced proteinuria, together with lower endothelial, glomerular, tubular, and composite EGTI scores, indicates that the functional improvement was accompanied by structural protection. Proteinuria reflects disruption of the glomerular filtration barrier and is a clinically relevant indicator of disease activity and long-term renal outcome in lupus nephritis (1,5); its attenuation is therefore consistent with preserved glomerular barrier integrity. GFR preservation was less pronounced and emerged primarily at later time points. This may reflect the greater susceptibility of filtration-barrier dysfunction to intervention relative to the susceptibility of established nephron loss or fibrosis, as well as variability from mortality and unequal sample availability during longitudinal follow-up (1,5,8). The GFR data should therefore be read as relative attenuation of late functional decline, not as normalization of filtration. Stable body weight across groups argues against a general-condition difference as an explanation for the renal response. Reduced glomerular IgG deposition further supports diminished immune-complex-associated renal injury. Glomerular immune complexes amplify inflammation through Fc receptor signaling, complement activation, leukocyte recruitment, and injury to podocytes and endothelial cells (1,24). Lower IgG fluorescence after treatment may reflect decreased immune-complex retention, improved filtration-barrier integrity, or reduced local inflammatory amplification, but does not establish reduced systemic autoantibody production. C3d deposition was not significantly altered, indicating that lower IgG was not accompanied by generalized suppression of terminal complement deposition (25).

Complement fragments can persist after other injury markers have improved, and stable C3d here is consistent with selective attenuation of immune-complex-associated injury rather than broad complement suppression. TUNEL/dUTP staining showed substantially lower dUTP-positive fluorescence in NP-treated than in saline-treated MRL/lpr kidneys, consistent with the improved Annexin V/PI profiles and greater metabolic viability in cytokine-injured glomerular cells. Together, these data support a reduction in cell-death-associated injury across tissue and cellular endpoints. Kidney proteomics identified coordinated changes in cellular-stress and immune pathways. Enriched biological processes included intrinsic apoptotic signaling, mitochondrial cytochrome-c release, oxidative-stress responses, Fc receptor signaling, and autophagosome organization (Figure 4D) - consistent with the reductions in glomerular IgG deposition, renal tissue injury, and DNA fragmentation.

A major finding of our research is that kidney proteomics identified treatment-responsive changes in apoptosis-, oxidative-stress-, autophagy, and immune-related pathways and revealed CDK2AP1 abundance restored toward the WT range, independently confirmed by kidney immunofluorescence. Because the analysis included four animals per group and treatment-responsive proteins were identified at nominal p-value and fold-change thresholds, these findings are exploratory and require further validation. The proteomics data is also validated by the reduced expression of Dnase1 in the MRL/lpr mice as compared to the WT mice, indicating that defects in the ability to degrade DNA contributes to lupus nephritis (26,27). The lack of difference in C3d deposition in the nanoparticle treated and untreated mice may be a reflection of local inflammation induced by DNA containing immune complexes, which may need additional treatments such as. Dnase1 infusion (28). CDK2AP1 was a prominent treatment-responsive protein. Initially identified as a CDK2-associated growth regulator, CDK2AP1 has been implicated in DNA replication, cell-cycle control, transforming growth factor-β signaling, senescence, and cell-fate regulation in nonrenal systems (12–14,29). CDK2AP1 abundance was lower in saline-treated MRL/lpr kidneys than in WT kidneys and increased toward the WT range with Col4-α3-NP treatment (Figure 4F). Kidney immunofluorescence confirmed greater CDK2AP1 immunoreactivity in treated MRL/lpr mice (Figure 5), although nephrin co-staining identified glomerular regions without demonstrating podocyte-specific expression.

CDK2AP1 function appears context-dependent; in several nonrenal and malignant-cell models, it has been associated with growth suppression and apoptosis (29,30). Increased renal CDK2AP1 abundance here accompanied reduced DNA fragmentation and improved glomerular-cell viability. CDK2AP1 restoration is therefore a feature of the treatment response that warrants mechanistic investigation for its role in cytoprotection. The cell-culture experiments support a broader cytoprotective effect of the nanoparticle formulation. Cytokine injury reduced live-cell proportions and increased total apoptosis in human podocytes and murine C166 endothelial cells; targeted nanoparticles shifted these profiles toward the untreated baseline. CCK-8 analysis showed significant improvement in podocyte metabolic viability, whereas the increase in C166 cells did not reach statistical significance. Blank nanoparticles and free prednisolone significantly improved C166 metabolic activity, suggesting that both the carrier and prednisolone contribute to endothelial responses. These cell-type-dependent findings argue against a uniform formulation effect and call for caution in interpreting CCK-8 as direct evidence of cell survival rather than metabolic activity. Viability in uninjured cells was unchanged, confirming no detectable basal cytotoxicity at the tested concentration. The in-vitro experiments do not directly evaluate Col4-α3-dependent targeting. Podocyte and C166 monocultures lack an intact glomerular basement membrane and therefore cannot reproduce the anatomical target that directs nanoparticle localization in vivo; they instead test the cellular effects of the complete formulation after direct exposure. Comparisons with free prednisolone and blank nanoparticles help distinguish drug- and carrier-associated responses but do not establish a targeting advantage under monoculture conditions. The benefit of Col4-α3 targeting is supported primarily by the previously demonstrated glomerular localization of the platform and its renal effects in vivo (9,15).

Cytokine-array profiling showed that treatment also remodeled the secretory responses of injured glomerular cells. In podocytes, targeted nanoparticles reduced C5/C5a, GDF-15, GM-CSF, and MIP-1α/MIP-1β, whereas C166 cells showed reductions in CCL20/MIP-3α, IGFBP-3, osteoprotegerin/TNFRSF11B, and VEGF. These distinct profiles are consistent with the different biological functions of podocytes and endothelial cells during glomerular inflammation (6,7,24). The shared direction of response suggests broad suppression of cytokine-responsive signaling rather than regulation of an identical mediator set in both cell types. Free prednisolone produced directionally similar changes for several analytes, but superiority of the targeted formulation cannot be inferred without direct statistical comparisons. The reduction in endothelial VEGF warrants particular caution. VEGF contributes to glomerular endothelial maintenance, and both excessive and insufficient VEGF signaling can disrupt the filtration barrier (31). Its decrease in cytokine-injured C166 cells may reflect normalization of injury-driven overproduction rather than a beneficial effect of VEGF suppression per se. More broadly, the human and mouse arrays contained different analyte panels and intensity scales; they demonstrate parallel biological remodeling but cannot be compared quantitatively across species. The data with these soluble mediators however, does establish that treatment with renal-targeted prednisolone containing nanoparticles will induce local reduction in proinflammatory mediators to offer protection from end-organ damage.

Several limitations apply. Whole-kidney proteomics combines signals from glomerular, tubular, vascular, interstitial, and immune-cell populations and cannot identify the cellular source of CDK2AP1 or the other treatment-responsive proteins (4,10,32). Sample sizes were small, and the proteomic enrichment results were based on nominally significant candidates. The MRL/lpr model reproduces important immunologic and renal features of lupus but does not capture the full heterogeneity of human lupus nephritis (16). Only female mice were studied. The in-vitro experiments used murine yolk-sac-derived C166 cells rather than primary human glomerular endothelial cells, and each analysis included three independent experiments. The human and mouse cytokine arrays were analyzed separately, and the absence of in vivo free-prednisolone, blank-nanoparticle, and nontargeted-prednisolone nanoparticle groups limits attribution of the renal response to targeting specifically. Ongoing mechanistic studies should determine whether CDK2AP1 is required for the cytoprotective response. Knockdown, overexpression, and rescue experiments in podocytes and primary glomerular endothelial cells will be necessary to establish causation. Measurement of cleaved caspase-3, cleaved PARP, caspase-3/7 activity, BAX/BCL-2 balance, and markers of mitochondrial injury would help define the relevant cell-death pathway. Cell-type-resolved CDK2AP1 colocalization - with nephrin or synaptopodin in podocytes and CD31 or endomucin in endothelial cells - would identify the renal populations in which abundance is restored. Direct in vivo comparisons with free prednisolone, blank nanoparticles, and nontargeted prednisolone-loaded nanoparticles would further separate drug, carrier, and targeting effects.

In conclusion, Col4-α3-targeted prednisolone nanoparticle treatment was associated with functional and structural renal protection, reduced glomerular IgG deposition, lower DNA-fragmentation-associated injury, CDK2AP1 restoration, improved cellular survival, and suppression of multiple inflammatory mediators. CDK2AP1 restoration was associated with the treatment response, but its functional necessity or sufficiency for cytoprotection remains unestablished. These findings support ongoing mechanistic work and position glomerulus-targeted prednisolone delivery as a strategy to limit renal injury with less reliance on systemic glucocorticoid exposure.

## AUTHOR CONTRIBUTIONS

Conceptualization: G.A., K.W., and R.L.; Methodology: G.A., K.W., and R.L.; Investigation: G.A., K.W., N.H.-S., D.R.C., N.H., S.C., Y.T., L.H., and G.R.; Formal analysis: G.A., K.W., and Z.T.; Validation: L.F.; Resources: S.S.M. and A.P.; Writing - original draft: G.A.; Writing - review and editing: all authors. All authors read and approved the final version of the manuscript.

## DATA AVAILABILITY

All the data and materials supporting the findings of this study are available within the article. Further enquiries can be directed to the corresponding authors.

## SUPPLEMENTAL MATERIAL

Supplemental Table S1. Hydrodynamic diameter and polydispersity index of nanoparticle formulations measured by dynamic light scattering. Available through Figshare for peer review: https://figshare.com/s/3f792e50b3009894c1ff.

