## Supplemental Table S1 for "Glomerulus-Targeted Prednisolone Nanoparticles Attenuate Experimental Lupus Nephritis and Restore CDK2AP1-Associated Molecular Programs"

Supplemental Table S1. Hydrodynamic diameter and polydispersity index of nanoparticle formulations measured by dynamic light scattering

| **Formulation** | **Independent replicate** | **Z-average diameter (nm)** | **PDI** |
| --- | --- | --- | --- |
| Col4-α3-NP | 1 | 129.6 | 0.267 |
|  | 2 | 137.1 | 0.315 |
|  | 3 | 143.3 | 0.328 |
|  | **Mean ± SD** | **136.7 ± 6.9** | **0.303 ± 0.032** |
| Nontargeted NP | 1 | 127.7 | 0.277 |
|  | 2 | 121.5 | 0.247 |
|  | 3 | 121.9 | 0.265 |
|  | **Mean ± SD** | **123.7 ± 3.5** | **0.263 ± 0.015** |
| Blank NP | 1 | 118.2 | 0.142 |
|  | 2 | 116.0 | 0.180 |
|  | 3 | 113.6 | 0.201 |
|  | **Mean ± SD** | **115.9 ± 2.3** | **0.174 ± 0.030** |

Values represent individual measurements from three independently prepared replicates of each formulation. Summary data are presented as mean ± SD. Dynamic light-scattering measurements were performed at 25°C. Z-average diameter represents the intensity-weighted hydrodynamic diameter. PDI, polydispersity index; NP, nanoparticle; SD, standard deviation.
